# Host sex shapes true hoppers’ symbiont abundance but rarely occurrence

**DOI:** 10.64898/2026.12.14.773826

**Authors:** Veronika Andriienko, Yoan Camilo Guzman Sarmiento, Diana Rojas Guerrero, Kamil Tylek, Małgorzata Sekuła, Adam Stroiński, Piotr Łukasik, Anna Michalik

## Abstract

Insect-associated microorganisms contribute to host nutrition, defence, and reproduction, but the factors shaping their occurrence and abundance may differ among host-microbe associations. Although microbial effects on host reproduction are well documented, how consistently host sex is associated with microbiome variation across natural populations and different symbiotic systems remains unclear. Here, we investigated sex-associated microbiome variation in true hoppers (Hemiptera: Auchenorrhyncha), which harbour diverse nutritional and facultative symbionts. We asked whether bacterial occurrence and abundance differ between females and males, whether these associations recur across host species and symbiont groups, and how sex compares with other sources of variation. We addressed these questions by combining bacterial 16S ribosomal RNA gene amplicon sequencing including spike-in-based abundance estimation, host mitochondrial barcoding, and joint species distribution modelling for 1,667 individuals of 16 species. Females had significantly higher estimated total bacterial abundance in 14 of the 16 species, with the difference often persisting after body-size correction. In the joint models, supported sex associations were more frequent and more consistently female-biased for abundance conditional on occurrence than for occurrence itself. Among 118 total host-symbiont abundance responses evaluated, 57 showed female bias, and three showed male bias. Female-biased abundance was particularly widespread among ancestral nutritional symbionts, occurring in 22 of 23 evaluated cases. These findings identify recurrent female-biased bacterial abundance across diverse host-symbiont associations and highlight the importance of distinguishing microbial occurrence from abundance when investigating sex-associated microbiome variation.

**Graphical abstract:** 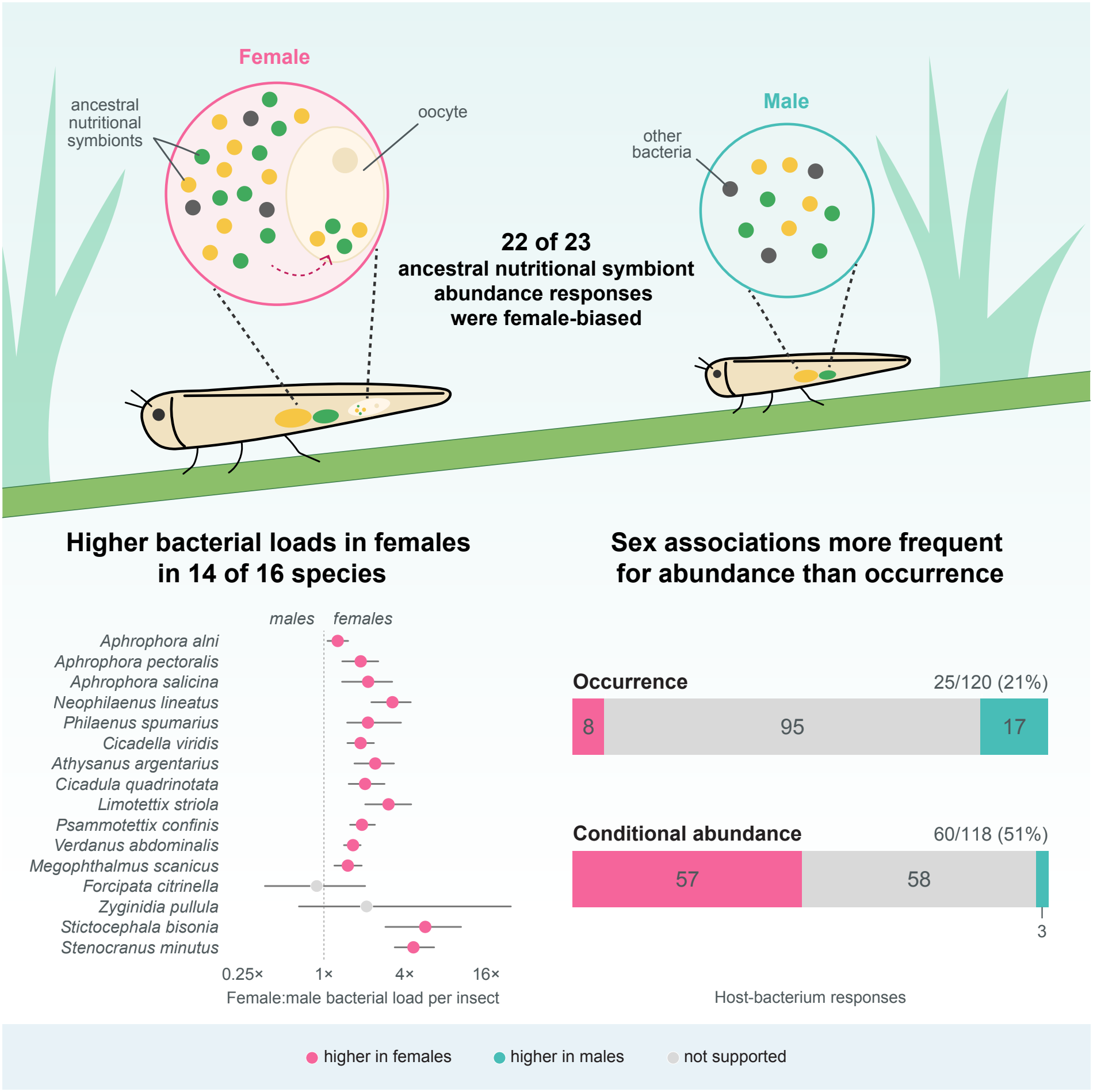

## Introduction

Insects owe much of their ecological and evolutionary success to associations with microorganisms that contribute to host nutrition, defence, reproduction, and adaptation to environmental conditions [1–3]. These associations range from ancient, obligate nutritional partnerships to facultative, environmentally acquired, and pathogenic interactions [4]. Their contrasting functions, routes of transmission, and evolutionary histories suggest that different factors may shape their distribution and abundance [5]. Host sex is one potentially important factor. Although some microbial symbionts are well known for their diverse effects on host reproduction [6], how consistently males and females differ in microbiota composition and abundance across natural populations, and whether these differences depend on the microbial associates involved, remains poorly resolved.

Microbiome variation arises at multiple biological scales. Across broad host lineages, evolutionary history and lifestyle shape microbial associations, while differences in diet and host plant specialization may contribute to variation among species [3, 7]. Among populations, local conditions such as climate, host plant use, and natural enemy pressure may shape microbial communities [8–10]. Within populations, variation among individuals may reflect host genotype, age, physiological condition, or exposure to microorganisms [11–13]. Sex may contribute to this variation through differences in nutritional demands and immune function [14], and the types and amounts of tissue available for microbial colonization, particularly reproductive tissue, creating different conditions for microbial persistence and growth. Our previous survey of wild phorid flies revealed sex-associated variation, particularly in facultative endosymbionts, but could not establish whether female-biased microbial abundance is a general feature of insect symbioses or whether it extends to ancient, obligate nutritional associations [15].

True hoppers (Hemiptera: Auchenorrhyncha) provide an opportunity to investigate these relationships across diverse microbial associations. This group includes leafhoppers, planthoppers, cicadas, and spittlebugs, all of which feed on nutrient-limited plant sap and depend on bacterial symbionts for nutritional supplementation [1, 16]. Their obligate bacterial symbionts typically inhabit bacteriomes, specialized host organs containing symbiont-bearing cells [17]. Most lineages retain ancient obligate symbionts, including *Candidatus* Karelsulcia and complementary nutritional partners such as *Ca.* Nasuia*, Ca.* Vidania, or *Ca.* Zinderia, which are typically vertically transmitted and fixed across host populations [18–21]. The acquisition of additional nutritional partners and replacement of ancestral ones have diversified these associations, giving rise to new combinations of co-obligate symbionts [22–24]. Moreover, these partnerships can involve yeast-like fungi, which coexist with or replace ancestral bacterial symbionts in some lineages of hoppers [22, 25]. Auchenorrhyncha also harbour facultative endosymbiotic bacteria, including *Wolbachia* and *Rickettsia*, and further associates whose roles remain uncertain [26]. These diverse, contrasting associations provide an excellent opportunity to investigate how host sex shapes microbial associations with different functions and evolutionary histories. However, whether sex-associated differences in microbiota composition and abundance recur across Auchenorrhyncha species and populations, and how their importance compares with other host and environmental factors, remains poorly understood. Because obligate nutritional symbionts are transmitted transovarially and, in some hosts, housed in sex-specific bacteriome tissue [17, 20], we predicted that any female bias in symbiont load should be strongest and most consistent in these ancient partners, and less predictable in facultative and environmentally acquired bacteria.

To test this, we compared bacterial occurrence and absolute abundance between females and males in 1,667 individuals of 16 Auchenorrhyncha species from 122 populations. We asked (1) whether the sexes differ in which bacteria they carry, in how much bacteria they carry, or both; (2) whether these differences are consistent across species and populations; (3) whether they depend on the functional category of the microbial partner; and (4) how host sex compares with geography, host mitochondrial lineage, and parasitoid infection as a source of variation.

## Materials and Methods

### Specimen sampling

A total of 1,667 adult individuals of 16 species from four Auchenorrhyncha families were processed: Aphrophoridae (*Aphrophora alni* (Fallén, 1805), *A. pectoralis* Matsumura, 1903, *A. salicina* (Goeze, 1778), *Neophilaenus lineatus* (Linnaeus, 1758), *Philaenus spumarius* (Linnaeus, 1758)), Cicadellidae (*Cicadella viridis* (Linnaeus, 1758), *Athysanus argentarius* Metcalf, 1955, *Cicadula quadrinotata* (Fabricius, 1794), *Limotettix striola* (Fallén, 1806), *Psammotettix confinis* (Dahlbom, 1850), *Verdanus abdominalis* (Fabricius, 1803) (= *Diplocolenus abdominalis*), *Megophthalmus scanicus* (Fallén, 1806), *Forcipata citrinella* (Zetterstedt, 1828), *Zyginidia pullula* (Boheman, 1845)), Membracidae (*Stictocephala bisonia* Kopp & Yonke, 1977), and Delphacidae (*Stenocranus minutus* (Fabricius, 1787)). Insects were collected with sweep nets from 122 populations in four regions: mainland Sweden, Gotland, Öland, and Poland, with each population sampled once (Fig. 1; Table S1). Specimens were preserved in 96% ethanol and stored at -20°C. Species were identified morphologically and confirmed with COI barcodes, and sex was determined from external reproductive structures. Only specimens without externally visible parasitoids were processed.

**Figure 1.**
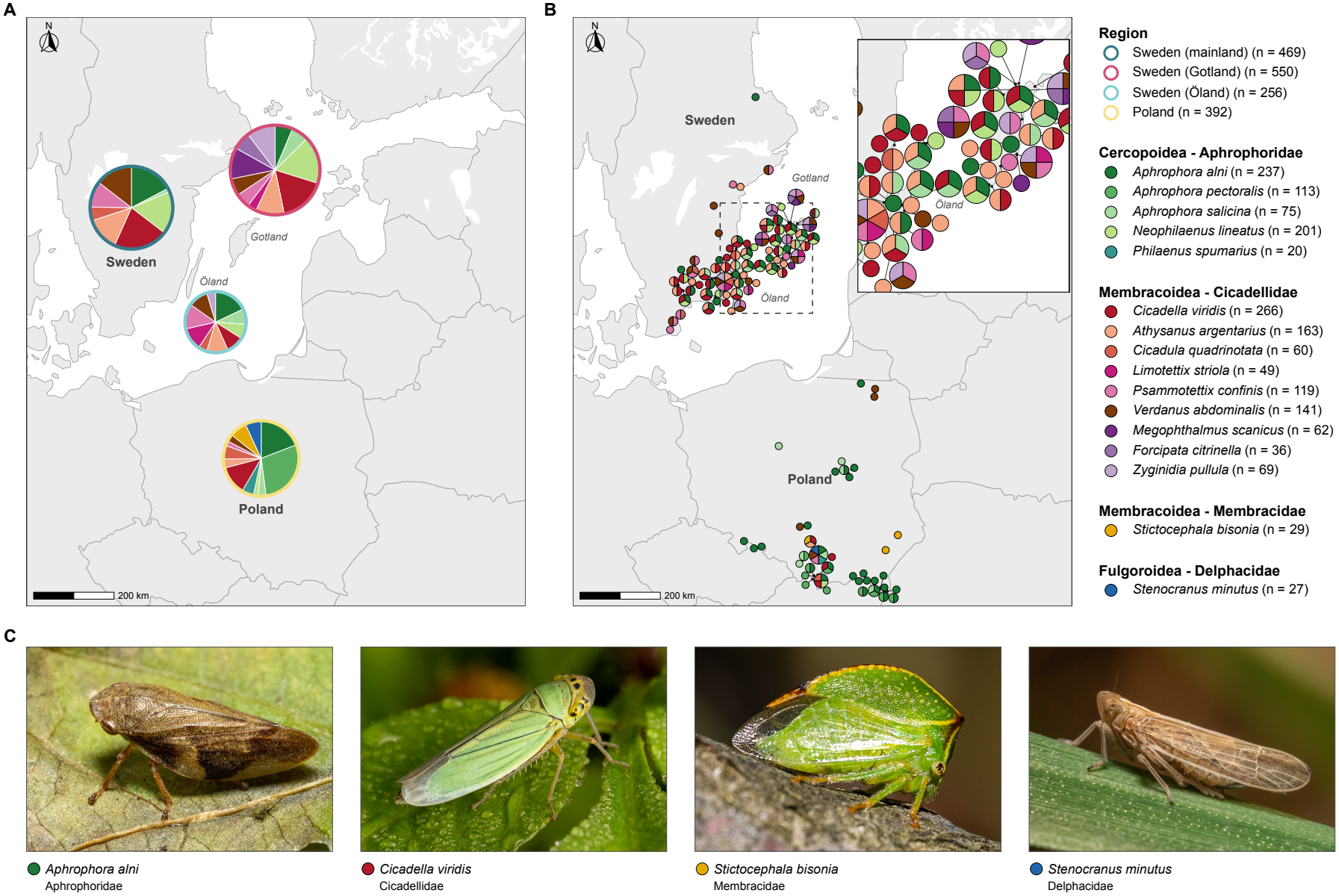
Sampling of 16 Auchenorrhyncha species across four regions in Sweden and Poland. (A) Sampling regions; pie charts show the proportions of species sampled in each region. (B) Sampling sites (122 populations); pies show the species collected at each site, with sites on Öland and Gotland enlarged in the inset. (C) Representatives of the four host families. Photos: Piotr Łukasik.

### Dry body mass measurement

To assess whether sex differences in bacterial load could reflect differences in body size, dry body mass was measured for adults of eight Auchenorrhyncha species. Specimens were oven-dried at 60°C for 4 h and allowed to cool to room temperature before weighing. For each species, one pool of 3-10 individuals per sex was weighed using a balance with a readability of 0.001 mg. Mean dry body mass per individual was calculated by dividing the mass of each pool by the number of individuals it contained.

### Amplicon library preparation and sequencing

DNA extraction and library preparation followed the protocol described in [15] (see Supplementary Methods for details). Briefly, each insect was homogenized in lysis buffer [27, 28] with proteinase K, and 20,000 copies of the spike-in plasmid Ec5502 [29] were added to one-fifth of the homogenate before DNA purification with SPRI beads. Six marker regions (bacterial 16S rRNA V4 and V1-V2, mitochondrial COI, fungal ITS1 and ITS2, and 18S rRNA V7-V8) were amplified in a two-step PCR (Table S2), and libraries were sequenced on an Illumina NextSeq 2000 (600-cycle P2 flow cells). Negative controls were included at the DNA extraction, first PCR, and indexing PCR stages, and positive controls at the DNA extraction and first PCR stages.

### Bioinformatic analysis

Amplicon sequencing data were processed using the workflow described in [15] (https://github.com/KarolHub/Phorid-Microbiota, details in Supplementary Methods). The demultiplexed reads were split by target, primer-trimmed, merged, quality-filtered, dereplicated, denoised, and screened for chimeras using PEAR [30], VSEARCH [31], UNOISE3 [32], and USEARCH [33]. Amplicon sequence variants (ASVs) were clustered into OTUs at 97% similarity, and taxonomy was assigned with SINTAX using MIDORI v239 [34] for COI and SILVA v138 [35] for 16S rRNA.

The 16S rRNA ASV table was decontaminated based on the negative controls (Fig. S1; File S1; Supplementary Methods). An ASV was retained as a putative symbiont only if its maximum relative abundance in biological samples was more than ten times its maximum in negative controls; flagged ASVs abundant in multiple samples were reviewed manually. Spike-in reads were separated and used for quantification. Non-target, unassigned or poorly resolved taxa, OTUs with ≤10 reads, and likely reagent contaminants [36] were then removed. To limit cross-sample contamination of the ancestral symbionts *Karelsulcia*, *Nasuia*, *Zinderia* and *Vidania*, only the most abundant OTU of each genus per host species was retained, and a genus was set to zero within a host species if detected in fewer than 50% of its individuals.

### Statistical analysis

All downstream analyses were conducted in R version 4.5.3 [37] using phyloseq version 1.52.0 [38] and vegan version 2.7-5 [39]. Absolute bacterial abundances were estimated by normalizing read counts to the extraction spike-in and correcting for the proportion of the homogenate used for DNA extraction (File S2; Supplementary Methods). Analyses included host-species × region combinations with at least two females and two males, and at least three of each sex for beta diversity.

Observed ASV richness, Shannon diversity [40], and Simpson diversity [41] were compared between sexes within each host species using Wilcoxon rank-sum tests [42]. Bray-Curtis dissimilarities of absolute ASV abundances [43] were compared using PERMANOVA [44], with permutations restricted within regions for species sampled in several regions, and multivariate dispersion was compared using betadisper. Region effects were tested in separate models. P-values were adjusted across host species with the Benjamini-Hochberg procedure [45].

Total absolute bacterial abundance was compared between sexes within each host species using Wilcoxon rank-sum tests. Consistency among populations was assessed with female:male ratios of geometric mean abundance in populations with at least three individuals of each sex (two-sided sign test) and with a linear mixed model of log-transformed abundance fitted with glmmTMB [46], with sex as a fixed effect and random intercepts and sex effects for host species and population. SIMPER [47] was used to describe the contributions of individual OTUs to Bray-Curtis dissimilarity between sexes.

### HMSC modelling

Hierarchical Modelling of Species Communities (HMSC) [48], a joint species distribution modelling framework [49], was used to assess the contributions of host sex, geography, host mitochondrial variation, and parasitoid presence to bacterial occurrence and abundance. Models were fitted separately for each host species, with all OTUs contributing ≥0.05% of the host species’ total absolute abundance as responses. A two-part hurdle approach separated occurrence, modelled with a probit model on presence-absence data, from abundance conditional on occurrence, modelled with a Gaussian model fitted to log-transformed, scaled abundances with zeros treated as missing. Host sex was included as a fixed effect, and sample identity, region, population within region, COI haplotype, and parasitoid presence as random levels where they varied within the host species.

Models were fitted with the Hmsc R package [50] using default priors and four MCMC chains, with the thinning interval increased until convergence (Supplementary Methods). Explained variation was partitioned among sex and the random levels. A sex effect was classified as supported when the posterior probability of a positive or negative coefficient was at least 0.95, separately for occurrence and abundance.

## Results

### COI barcoding confirms host identity and reveals haplotype variation and parasitoid occurrence

COI barcodes were recovered for all 1,667 individuals representing 16 morphologically delimited Auchenorrhyncha species, with 20-266 individuals per species (Table S3). The 184 host haplotypes clustered into 16 species-level clades, and all COI-based assignments matched the morphological identifications. Haplotype richness ranged from one in *L. striola* (49 individuals from Gotland and Öland) to 32 in *C. viridis*.

Parasitoid COI sequences were detected in 102 of 1,667 individuals (6.1%) from ten host species, although none of the examined specimens showed externally visible signs of parasitism (Table S1). Most detections were assigned to pipunculid flies, and three to dryinid wasps of the genus *Gonatopus*. Detection prevalence was highest in *F. citrinella* (10 of 36 individuals, 27.8%) and *N. lineatus* (43 of 201 individuals, 21.4%), and no parasitoid sequences were detected in the remaining six host species.

### Auchenorrhyncha species harbour distinct but individually heterogeneous microbiomes

After decontamination and filtering, individuals retained a median of 39,430 bacterial 16S rRNA V4 reads (range 24-408,373; Table S1), with the lowest counts in the two Typhlocybinae species, *F. citrinella* and *Z. pullula*. Read counts for the other markers are given in Files S3-S6.

The final dataset contained 2,163 ASVs, grouped into 720 OTUs (File S1). Despite this diversity, each insect’s microbiome was dominated by a few OTUs – a median number of OTUs exceeding 1% of all bacterial reads in an insect was only three, and the five most abundant OTUs together accounted for 99.2% of reads in a sample on average. Which OTUs dominated differed among host species, giving each species a characteristic profile, with further variation among individuals (Fig. 2).

**Figure 2.**
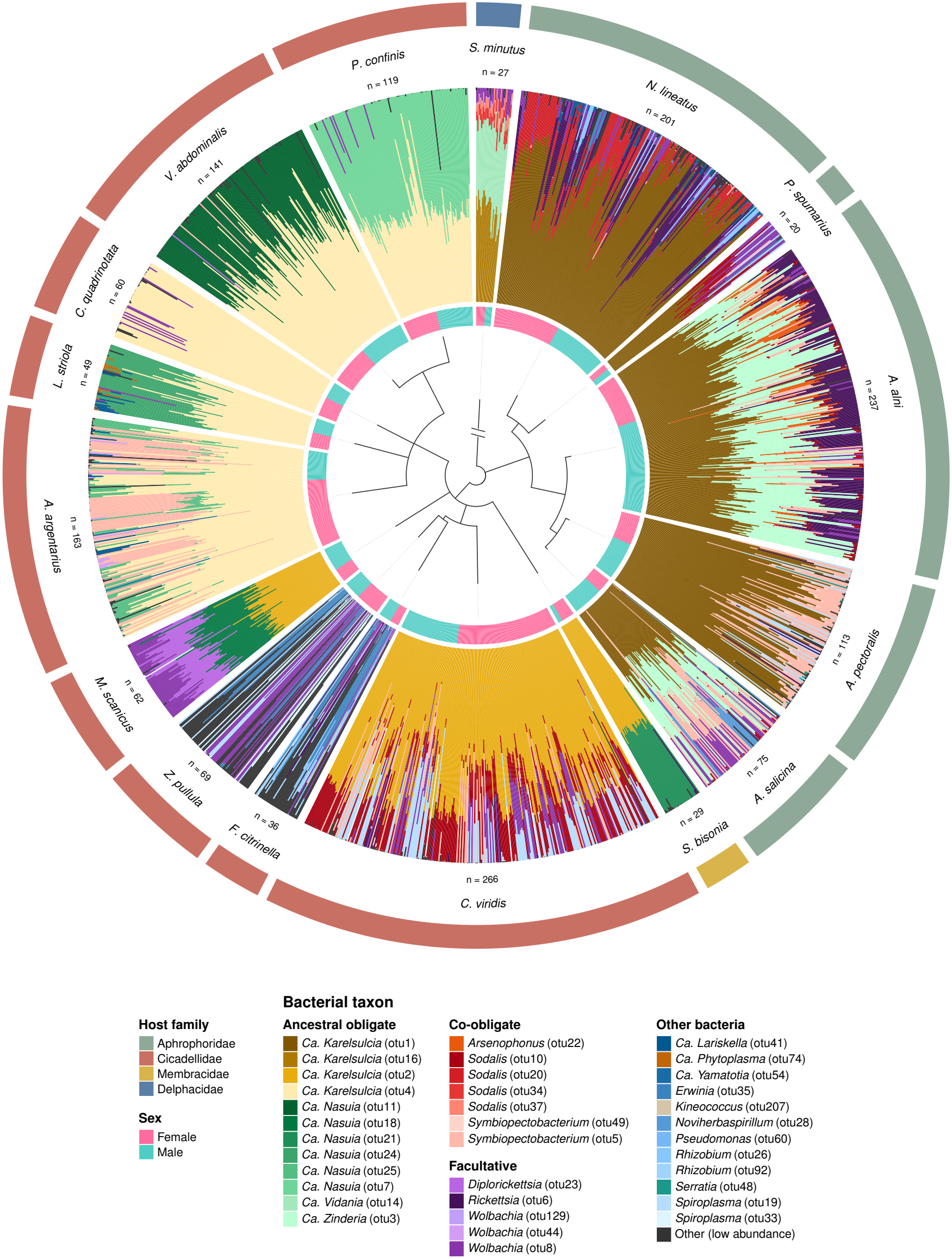
Individual-level bacterial community composition by host species and sex across 16 Auchenorrhyncha species. Each stacked bar represents one insect, with coloured segments indicating the relative abundances of bacterial OTUs, labelled by genus and divided into functional categories. Individuals are sorted by species and sex; sector widths are proportional to the number of individuals represented. The inner ring indicates host sex, and the outer ring indicates host family. The host tree is based on complete COI genes assembled from metagenomes or published mitogenomes of 14 species [51], and on 418-bp COI barcodes for *F. citrinella* and *Z. pullula*. The tree is rooted on the planthopper *S. minutus*, and its topology was constrained to the monophyly of Cercopoidea and Membracoidea [52, 53] and of Typhlocybinae [54].

Ancestral nutritional symbionts dominated the bacterial communities of 14 species, and *Karelsulcia* was present in every individual of these species. Co-infecting microbes represented three patterns. In nine species, *Karelsulcia* occurred with its ancestral betaproteobacterial partner: *Nasuia* in leafhoppers and the treehopper *S. bisonia*, *Zinderia* in spittlebugs, and *Vidania* in the planthopper *S. minutus*. In four species, this ancient partner was missing, and another bacterium was abundant instead: *Sodalis* in *P. spumarius*, *N. lineatus*, and *C. viridis*, and *Symbiopectobacterium* in *A. pectoralis*. In *C. quadrinotata*, *Karelsulcia* alone made up a median of 99.8% of bacterial reads, and ITS1 sequences indicated a fungal partner from the Ophiocordycipitaceae. Some species also carried additional bacteria: *Sodalis* in *A. alni*, *Diplorickettsia* and *Wolbachia* in *M. scanicus*, and both *Sodalis* and *Wolbachia* in *S. minutus* (Fig. 2).

The two Typhlocybinae species lacked ancestral nutritional symbionts and most often carried *Wolbachia* (53% and 41% of individuals, respectively) and, in *Z. pullula*, *Spiroplasma* (35%), together with *Erwinia*, *Rhizobium*, *Pseudomonas,* and other bacteria. Their communities were less dominated by a few OTUs, with the five most abundant accounting for 83.8% and 90.7% of reads, compared with over 99% in other species.

### Bacterial prevalence and sequence-level variation differ among host-symbiont systems

Grouping the data by host species and sex highlighted the contrast between core nutritional symbionts and more variably distributed bacteria (Fig. 3; Table S4). Ancestral nutritional symbionts generally showed perfect prevalence in both females and males and, when present, often accounted for most bacterial reads, and putative co-obligate symbionts were consistently detected in their host species. Facultative endosymbionts and other bacteria were more variable, ranging from widespread OTUs at low abundance to OTUs that reached high relative abundance in only a few individuals. This contrast was clearest in *F. citrinella* and *Z. pullula*, which lack ancestral nutritional symbionts and instead carried several putative facultative endosymbionts and other bacteria at variable prevalence. Prevalence rarely differed between the sexes for the dominant ancestral symbionts. Larger differences occurred in some facultative, putative co-obligate and low-prevalence OTUs, but their direction varied among host species.

**Figure 3.**
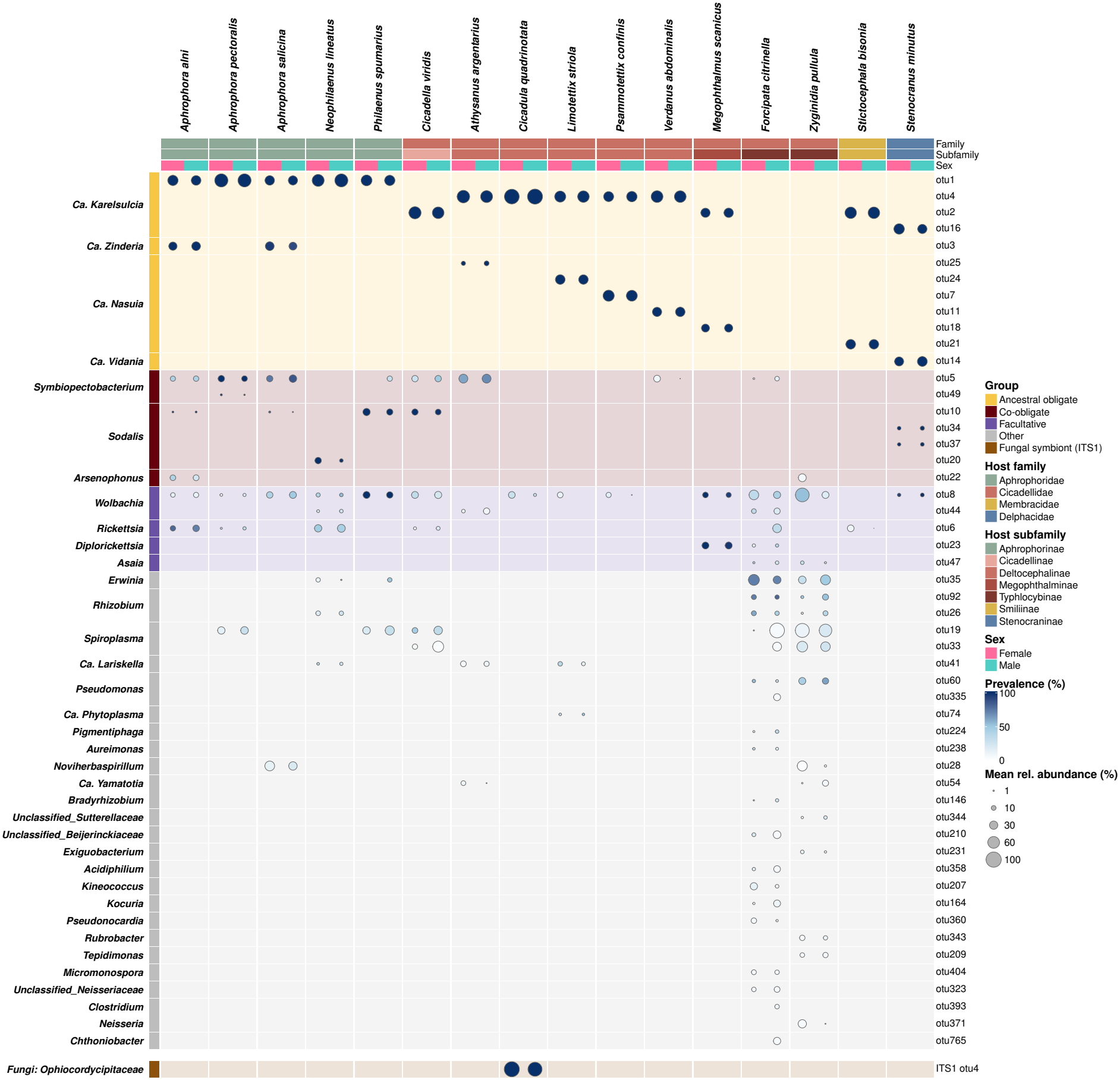
Prevalence and mean relative abundance of bacterial OTUs and the fungal symbiont by host sex across 16 Auchenorrhyncha species. Dot colour indicates prevalence, dot size indicates mean relative abundance in individuals where the taxon was detected. Bacterial OTUs with ≥0.5% mean relative abundance in at least one species are shown. The fungal row is based on ITS1 data.

Analysis at single-nucleotide resolution revealed additional variation hidden by OTU clustering (Fig. S2; Table S5). Most ancestral symbiont OTUs, including *Karelsulcia* and its betaproteobacterial partners, were dominated by a single ASV within each host species. Fine-scale variation was more common among co-obligate and facultative symbionts, possibly reflecting distinct rRNA operon copies within their genomes: individual *P. spumarius* and *S. minutus* often carried several *Sodalis* ASVs, and *M. scanicus* several *Wolbachia* ASVs.

### Sex-associated differences in microbiome diversity and community structure vary among host species

PERMANOVA on Bray-Curtis dissimilarities, calculated from spike-in-normalized absolute ASV abundances, detected significant sex-associated differences in bacterial community structure in all 16 host species (q < 0.05; Fig. 4, Table S6). Sex-associated R² was highest in *S. minutus* (0.645), with other relatively large values in *S. bisonia* (0.398) and *P. spumarius* (0.308). The smallest effect occurred in *A. alni* (R² = 0.023), and statistical support was weakest in *F. citrinella* (q = 0.046).

**Figure 4.**
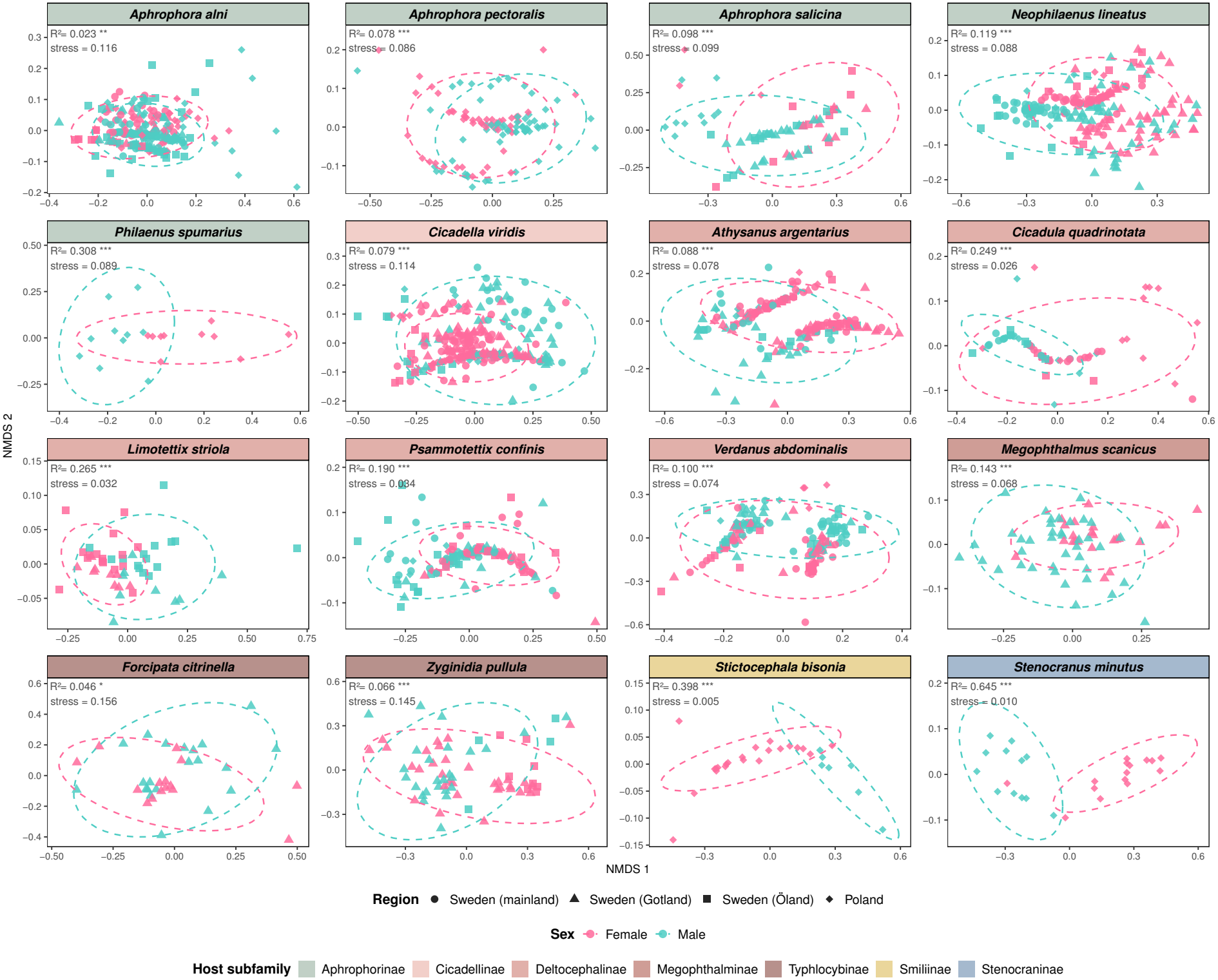
Non-metric multidimensional scaling (NMDS) of Bray-Curtis dissimilarities calculated from spike-in-normalized absolute ASV abundances across 16 Auchenorrhyncha species. Points are coloured by host sex and shaped by geographic region. Dashed lines represent 95% data ellipses for females and males. R² is the PERMANOVA effect size of sex. NMDS stress is reported for each species and indicates how well the ordination represents dissimilarities. Significance levels: *** q < 0.001, ** q < 0.01, * q < 0.05.

Ten species were sampled in more than one region, so the effects of sex and region could be separated. In all ten, the sex effect remained significant after accounting for region (permutations restricted within regions), with R² ranging from 0.023 in *A. alni* to 0.265 in *L. striola*. Bacterial communities also differed significantly between sampling regions in nine of the ten species. The exception was *L. striola*, in which communities from different regions were similar (R² = 0.020, q = 0.383). Thus, both sex and geography were associated with community structure in most species sampled across regions.

Some distinct clusters within species reflected dominant symbionts rather than sex or region. Individuals of *V. abdominalis* carried one of two *Nasuia* ASVs, and *A. argentarius* communities separated by the presence of *Symbiopectobacterium* (64% of individuals; Fig. 4). Finally, females and males differed in multivariate dispersion in *C. viridis*, *C. quadrinotata* and *V. abdominalis* (q < 0.05; Table S6), which may partly account for their PERMANOVA results.

In contrast, sex differences in alpha diversity were found in only a few species (Fig. S3; Table S6). Diversity, measured as observed richness, Shannon diversity (richness and evenness) and Simpson diversity (weighted towards dominant ASVs), was significantly higher in females in *L. striola* (all three measures), *N. lineatus* (Shannon and Simpson), *P. confinis* (Simpson) and *S. minutus* (richness), and in males in *Z. pullula* (Shannon and Simpson), *S. bisonia* (Shannon) and *N. lineatus* (richness). Unlike Bray-Curtis dissimilarities of absolute abundances, which respond to bacterial load, diversity indices depend only on which ASVs are present and in what proportions. Sex differences in community structure therefore mainly reflect the abundance of the same dominant symbionts rather than which taxa are present.

### Females consistently harbour greater symbiont abundances than males

Total spike-in-normalized bacterial abundance was significantly higher in females than in males in 14 of the 16 host species analysed (q < 0.011; Fig. 5; Table S7). No species showed a significant male-biased difference. Among species with significant differences, female-to-male estimated abundance ratios (Hodges-Lehmann estimates) ranged from 1.3 in *A. alni* to 4.6 in *S. minutus* and 5.6 in *S. bisonia*. No significant difference was detected in the two Typhlocybinae species, *F. citrinella* and *Z. pullula* (q = 0.874 and q = 0.291, respectively).

**Figure 5.**
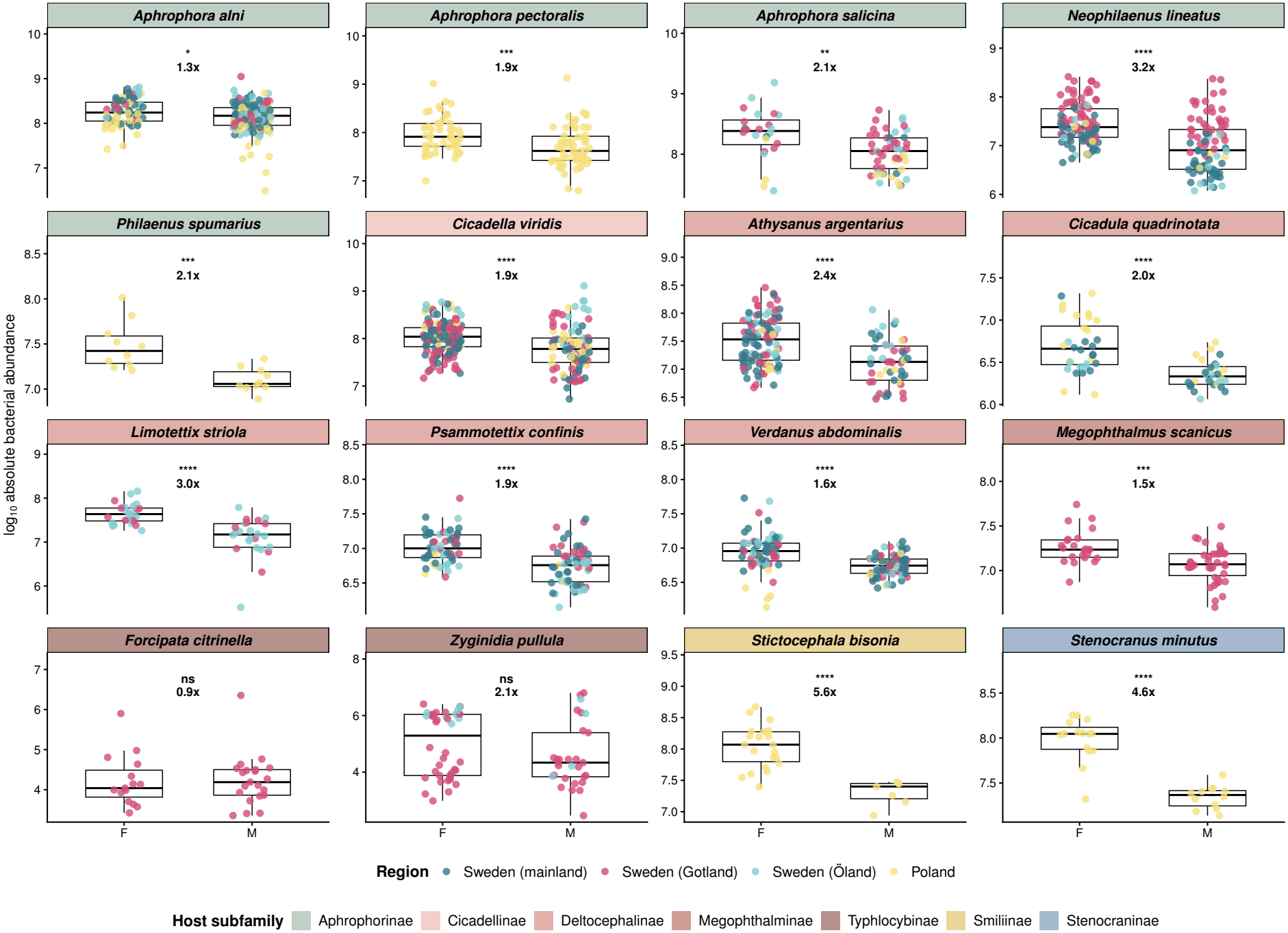
Total absolute bacterial abundance by host sex across 16 Auchenorrhyncha species. Box plots show the median and interquartile range by sex; points are individual specimens, coloured by geographic region. Annotations give the Wilcoxon rank-sum test significance (FDR-adjusted) and the female:male ratio (Hodges-Lehmann estimate) for each species. Y-axes are scaled independently per species. Significance levels: **** q < 0.0001, *** q < 0.001, ** q < 0.01, * q < 0.05, ns – not significant.

The female bias in bacterial abundance was also consistent among populations within host species (Fig. S4). The female:male ratio exceeded one in 71 of the 77 populations with at least three individuals of each sex (sign test, p < 0.001), and the six exceptions each occurred in a different host species. Across all individuals, a mixed model accounting for host species and population estimated that females carried 1.97 times more bacteria than males (95% CI 1.70-2.28).

Sex differences in total bacterial load were mirrored by differences in estimated abundances of individual bacterial genera (Fig. 6; Table S8). Female bias was most consistent among ancestral nutritional symbionts. *Karelsulcia* was more abundant in females in all 14 host species that carry it (all q < 0.004), as were *Nasuia* in five of six species, *Zinderia* in one of two and *Vidania* in *S. minutus*. Putative co-obligate and replacement symbionts showed the same pattern, with *Sodalis* more abundant in females in five species (*A. salicina*, *N. lineatus*, *P. spumarius*, *C. viridis* and *S. minutus*) and *Symbiopectobacterium* in *A. pectoralis* and *A. argentarius* (all q < 0.01).

**Figure 6.**
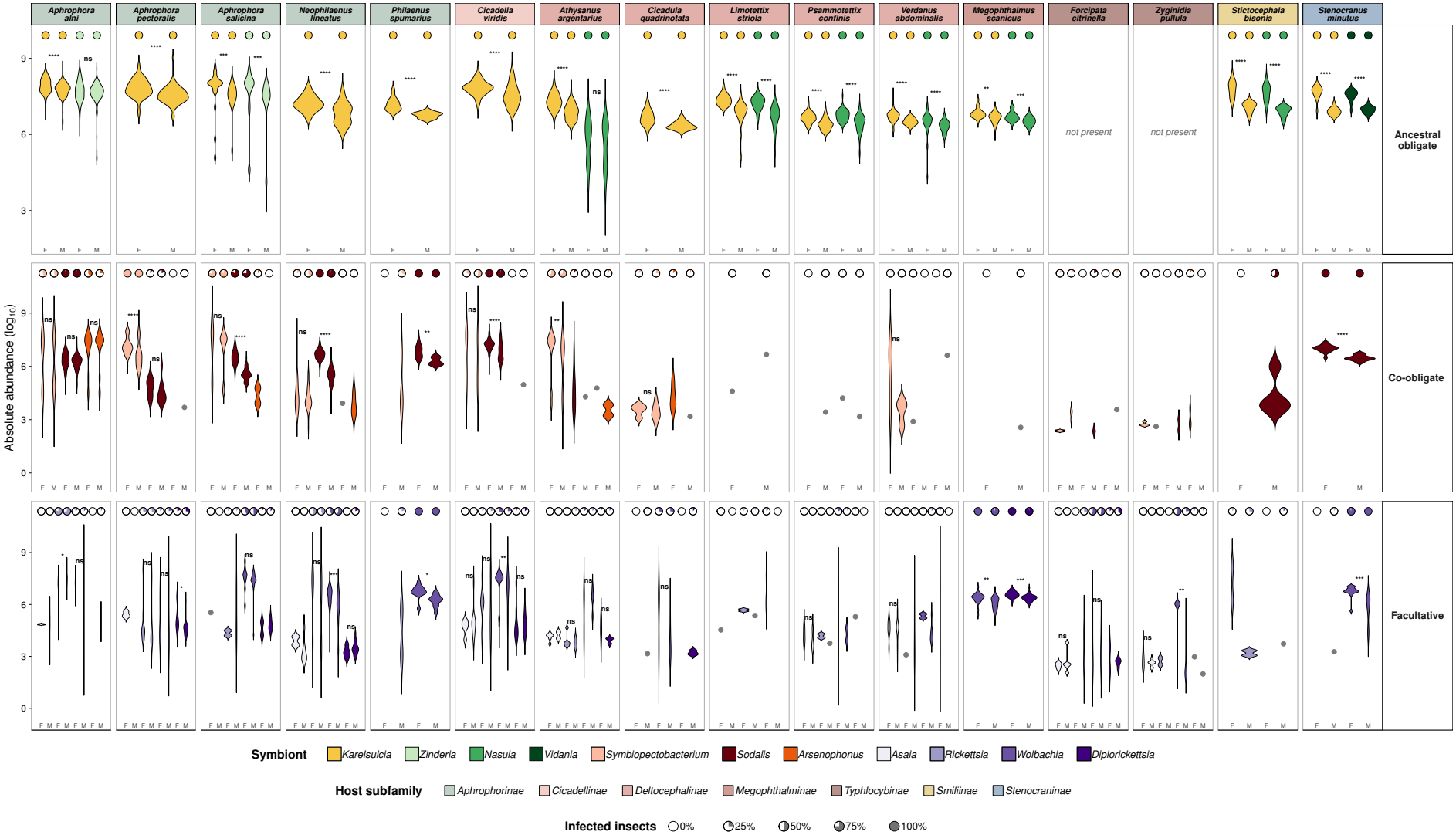
Absolute abundance of individual bacterial genera by host sex across 16 Auchenorrhyncha species, grouped into three symbiont categories: ancestral obligate symbionts (*Karelsulcia*, *Nasuia*, *Vidania*, *Zinderia*), co-obligate symbionts (*Sodalis*, *Symbiopectobacterium, Arsenophonus*), and facultative symbionts (*Wolbachia*, *Rickettsia*, *Asaia*, *Diplorickettsia*). Violin plots show the distribution of abundance among infected individuals. Asterisks indicate significance from two-sided Wilcoxon rank-sum tests comparing females and males within each species-symbiont combination (FDR-corrected within each symbiont category). Significance levels: **** q < 0.0001, *** q < 0.001, ** q < 0.01, * q < 0.05, ns – not significant.

Sex-associated patterns were more variable among facultative bacteria. Among individuals with detections, *Wolbachia* was more abundant in females in six host species (*N. lineatus*, *P. spumarius*, *C. viridis*, *M. scanicus*, *Z. pullula* and *S. minutus*), including *Z. pullula* despite its lack of a difference in total bacterial load, and *Diplorickettsia* in *A. pectoralis* and *M. scanicus*. In contrast, *Rickettsia* was more abundant in males in *A. alni* (q = 0.013).

An important caveat related to these measures is that females were heavier than males in all eight species weighed (dry mass ratio 1.17-2.83; Table S7). Per unit of dry mass, the female bias in bacterial load remained about twofold in *N. lineatus*, *A. argentarius*, and *L. striola*, was reduced in *Z. pullula* (1.48), and was near parity or reversed in *V. abdominalis*, *M. scanicus*, *A. alni*, and *C. viridis* (0.66-1.16).

### Drivers of bacterial occurrence and abundance differ among host species

HMSC models, implemented separately for each host species, assessed the relative contributions of sex, region, population, mitochondrial haplotype, and parasitoid presence to bacterial OTU occurrence and abundance conditional on presence (Fig. 7). Model performance differed among host species and between the two model types (Table S9). Explanatory fit was moderate for occurrence (mean Tjur’s R² 0.20) and high for conditional abundance (mean R² 0.82). In contrast, two-fold cross-validated predictive performance was low for both (means 0.10 and 0.13). Thus, the models captured substantial structure in the sampled data but had limited predictive power for specific individuals.

**Figure 7.**
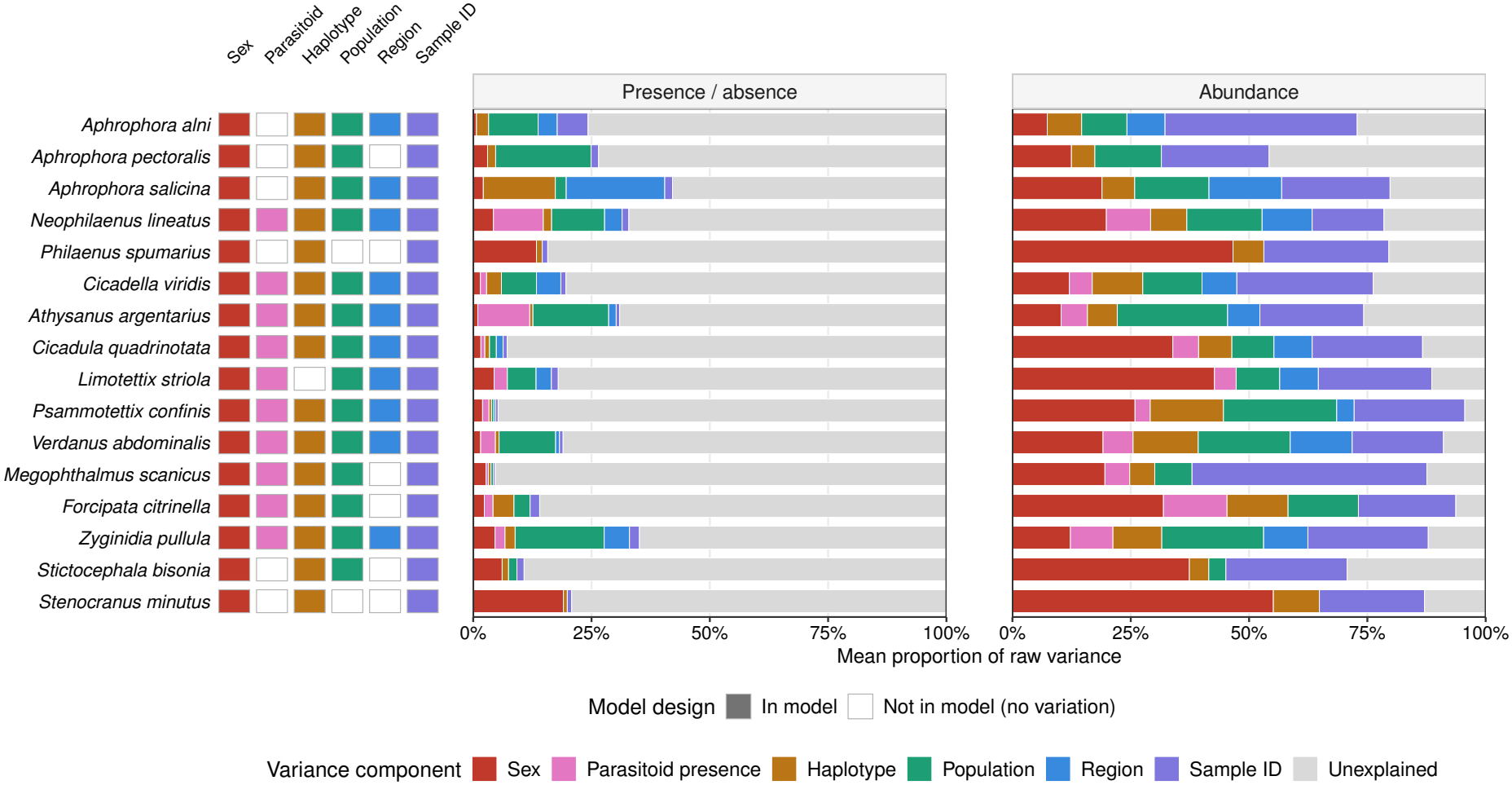
Variance partitioning of bacterial occurrence and abundance within host species. Bars show proportions of total raw variance averaged across bacterial responses in separate host-specific HMSC models. Bacterial responses with no variation in occurrence, including obligate symbionts present in all sampled individuals of a host species, were excluded from the occurrence models. Coloured segments represent contributions from host sex, parasitoid presence, host haplotype, population, region and sample ID; grey indicates unexplained variance.

Population made the largest average contribution to occurrence variation (mean 8.0%, median 6.7% across 14 species) and was the largest component in eight species (Fig. 7; Table S9), followed by region (4.6%; 10 species), sex (4.4%; 16 species), parasitoid presence (3.5%; 10 species), mitochondrial haplotype (2.5%; 15 species), and the individual-level random effect (1.5%; 16 species). Sex was the largest component in six species. Individual OTUs could show much stronger associations (Fig. S5; Table S10): parasitoid presence explained 83.9% of occurrence variation in *Wolbachia* (OTU44) in *N. lineatus* and 73.7% in *Lariskella* (OTU41) in *A. argentarius*, and sex explained 57.0% of variation in *Wolbachia* (OTU129) presence in *S. minutus*.

The conditional-abundance models explained on average 81.5% of abundance variation (Fig. 7; Table S9). The individual-level random effect (25.8%) and sex (25.3%) were the largest average components, followed by population (14.3%), region (9.1%), mitochondrial haplotype (8.6%) and parasitoid presence (6.7%). Sex was the largest component in eight species, ranging from 7.4% in *A. alni* to 55.1% in *S. minutus*.

Large sex components occurred in both ancestral symbionts and other associates (Fig. S5; Table S10), for example *Karelsulcia* (OTU16; 76.2%) and *Vidania* (OTU14; 72.3%) in *S. minutus*, *Sodalis* (OTU20) in *N. lineatus* (70.0%) and *Rickettsia* (OTU6) in *S. bisonia* (70.6%). Parasitoid presence, included in the models of ten host species, explained on average 8.3% of abundance variation per bacterial response, but much more in some cases, notably *Wolbachia* (OTU44) in *N. lineatus* (70.0%) and *F. citrinella* (66.1%).

### Host sex affects bacterial abundance more consistently than occurrence

Supported sex associations with occurrence were infrequent and varied in direction (Fig. 8A; Table S10). Of 120 occurrence responses, 17 showed higher occurrence in males, 8 in females, and 95 lacked support (posterior probability <0.95). Male-biased associations were concentrated in *N. lineatus* (eight) and *P. spumarius* (three), whereas female-biased associations mostly involved *Wolbachia* in *L. striola*, *P. confinis*, *Z. pullula* and *S. minutus*. Nine of the 25 supported associations involved bacteria detected in only one sex.

**Figure 8.**
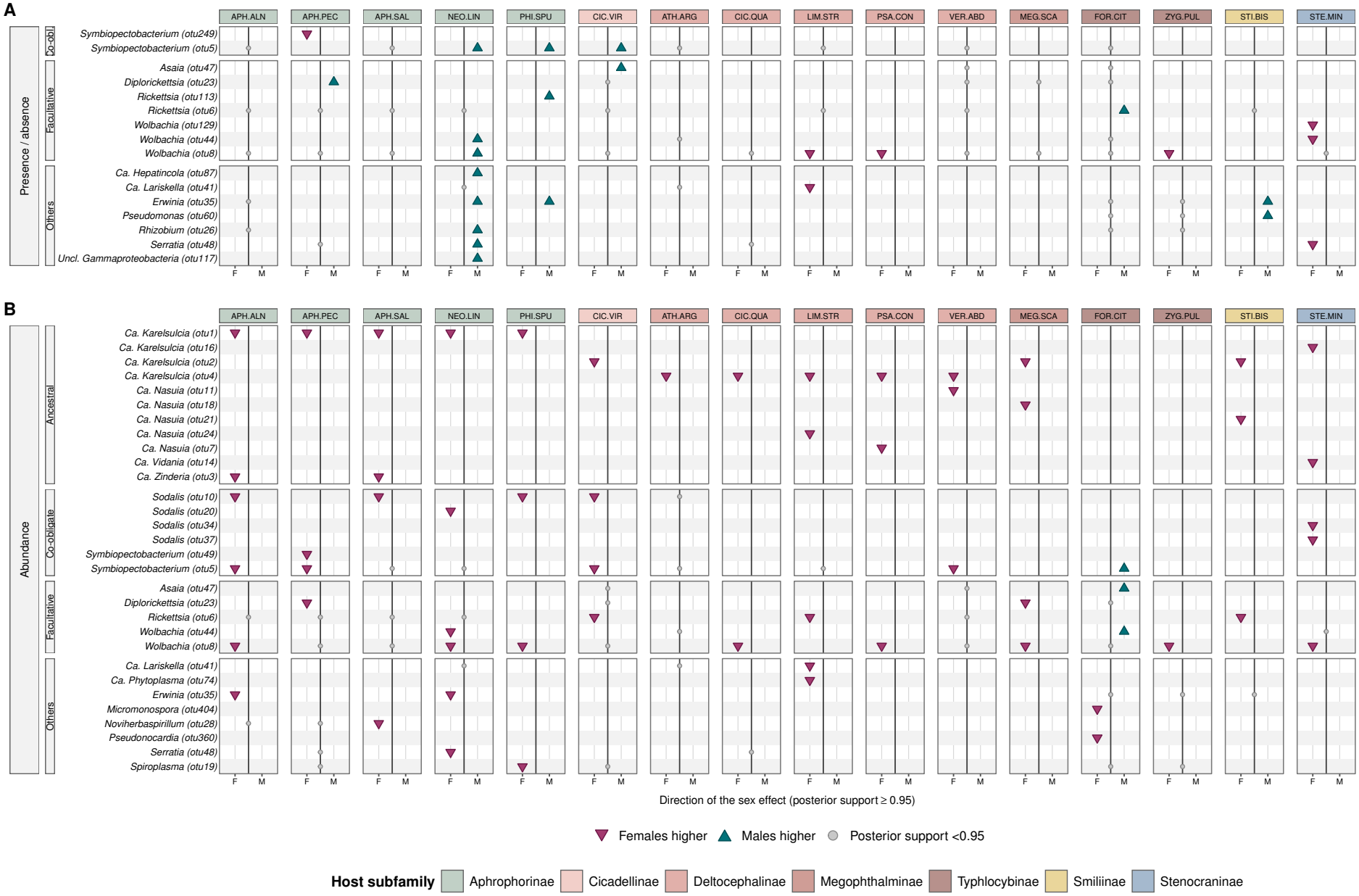
Host-sex effects on bacterial presence (A) and abundance (B) across 16 Auchenorrhyncha species, estimated with host-specific HMSC models. Only taxa with posterior support ≥0.95 in at least one host are shown. Downward triangles (left of the line) indicate higher values in females, and upward triangles (right) indicate higher values in males. Circles indicate support <0.95; blank cells, host-bacterium combinations not modelled.

In contrast, sex associations with conditional abundance were frequent and predominantly female-biased (Fig. 8B; Table S10). Of 118 responses with detections in both sexes, 57 showed higher abundance in females and three in males, all in F. citrinella (*Symbiopectobacterium* OTU5, *Wolbachia* OTU44 and *Asaia* OTU47). Every host species had at least one female-biased response. Female bias was most consistent among ancestral nutritional symbionts (22 of 23 responses; the exception was *Nasuia* in *A. argentarius*), followed by putative co-obligate (12 of 21) and facultative symbionts (14 of 32), including *Wolbachia*, *Rickettsia* and *Diplorickettsia*.

Occurrence and abundance associations did not always agree. Of nine host-bacterium combinations supported for both, six were detected more often in males but were more abundant in females when present, including *Wolbachia* (OTUs 8 and 44) in *N. lineatus*, whereas *Wolbachia* (OTU8) in *P. confinis* and *Z. pullula* and *Lariskella* (OTU41) in *L. striola* were female-biased in both.

## Discussion

Sex is a fundamental source of physiological variation within animal species: females and males differ in reproductive investment, nutritional requirements, metabolism and immunity, potentially creating distinct environments for microbial symbionts [14]. In most insects, including leafhoppers, females are the larger sex [55], and in leafhoppers egg maturation increases body mass and lipid reserves, with eggs making up to a third of female dry mass [56], which may provide more space and resources for symbiont populations. Whether such differences translate into consistent differences in symbionts across host species and natural populations has remained unclear. In our survey of 16 Auchenorrhyncha species, host sex was associated far more consistently with bacterial abundance than with occurrence. Females harboured higher total bacterial loads, especially of ancestral nutritional symbionts, whereas sex differences in which bacteria were present were infrequent and inconsistent in direction, and the two Typhlocybinae species lacking ancestral symbionts showed no female bias in total load.

### Diverse symbiotic systems provide a comparative framework for assessing sex-associated microbiome variation

The 16 species represent markedly different symbiotic systems, from conserved ancestral symbiont pairs to symbiont replacements and variably distributed facultative bacteria. Hosts carrying *Sodalis* or *Symbiopectobacterium* in place of an ancestral betaproteobacterial partner parallel replacements in Philaenini spittlebugs [11, 57], the Ophiocordycipitaceae signal in *C. quadrinotata* matches the yeast-like symbiont described in this host [25], resembling fungal replacements of bacterial symbionts in cicadas [22], and the Typhlocybinae, after shifting from vascular sap to nutritionally more balanced parenchyma cell contents [58], lack ancestral symbionts and host more diverse microbiota [59]. This diversity in microbiota composition, shown here for most species for the first time, mirrors the turnover of nutritional symbioses across sap-feeding Hemiptera [25, 57, 60] and provides a framework for addressing the question whether sex-associated variation in prevalence and abundance depends on the microbial partner’s functional category.

Sampling across species, geographic regions, and populations, with extensive replication of both sexes within populations, allowed the relative importance of several major drivers of host–microbe associations to be resolved. COI amplicon data for every individual provided a particularly valuable explanatory layer. These data confirmed the morphological identifications and also revealed substantial mitochondrial diversity within most host species and parasitoid infections in 6.1% of insects. Such haplotype diversity is valuable on its own for resolving the genetic structure, biogeography, and evolutionary history of insect species [21, 61] – but also, together with parasitoid information, it has proven an important explanatory variable for the distribution of particular microbes [11, 15].

A central result of this study is that functionally different microbes respond differently to the same drivers within host species. Ancestral nutritional symbionts, and the microbes that replaced or complemented them, were present in nearly all individuals, highly abundant, and consistently more abundant in females. Facultative endosymbionts were strongly structured by host species and often by host genotype, and some strains were more prevalent and abundant in females, possibly reflecting reproductive manipulation [6, 62]. The occurrence of others was largely explained by parasitoid presence, suggesting the parasitoids as their true hosts [11, 63]. Separating these functional categories is therefore more informative than treating the microbiota as a whole or as an assemblage of uniform entities [5, 64].

### Host sex is associated more consistently with bacterial abundance than with occurrence

Bacterial loads can differ by orders of magnitude among individual insects, even within species, and incorporating abundance into microbiota comparisons is a major development in the field [15, 64, 65]. Using spike-in-based quantification, we distinguished two layers of host-microbe associations, bacterial presence and abundance, and examined how each varied with host sex. Previous studies have reported sex-associated differences in symbiont abundance in individual insect systems, including a rice-associated leafhopper [66], wild phorid flies [15], and psyllids, where females can harbour higher titres of symbionts than males [67, 68]. Our results extend these observations across phylogenetically and symbiotically diverse Auchenorrhyncha and show that the female bias concerns abundance rather than occurrence.

Female-biased abundance was most consistent among ancestral nutritional symbionts. Their near-universal occurrence in both sexes meant that sex-associated differences were expressed primarily in abundance rather than in presence. Two features of nutritional symbioses may contribute to this pattern. First, the symbionts are transmitted transovarially, migrating from the bacteriocytes into developing oocytes [20], potentially increasing whole-insect symbiont loads in females. Second, investment in symbiont-bearing organs can differ between the sexes: in planthoppers, bacteriomes are much smaller in males than in females, and females hosting *Vidania* possess an additional *Vidania*-containing bacteriome in the rectal organ [17]. In the whitefly *Bemisia tabaci*, bacteriocytes proliferate in females but degenerate in males [69], and in the psyllid *Bactericera cockerelli*, females have more bacteriocytes than males but the same *Carsonella* density within each bacteriocyte [70]. Greater whole-insect abundance in females may therefore reflect more symbiont-bearing tissue rather than denser infection. Body size likely contributes as well, because females were heavier than males in all weighed species. Per unit dry mass, females still carried about twice the bacterial load of males in three species, but the ratio was near parity or reversed in four (Table S7). As dry mass was measured on pooled insects, these ratios are approximate, and the female bias applies per insect rather than necessarily per unit of tissue.

Host species that depart from the general pattern of female-biased abundance support it being driven by bacteriome-associated, vertically transmitted symbionts. The two Typhlocybinae, which lack ancestral nutritional symbionts, showed no clear sex difference in total load, and all three male-biased abundance responses occurred in *F. citrinella*, where parasitoids were also detected more often in males and parasitoid-derived bacteria may contribute to the patterns. Because these two species also share feeding ecology and ancestry, these explanations cannot be separated. Conversely, co-obligate and replacement symbionts, which are also transmitted transovarially, shared the female bias, as did *C. quadrinotata*, which retains *Karelsulcia* with a yeast-like symbiont.

Facultative bacteria were less consistent, and some patterns may reflect effects on host reproduction rather than host investment. This heterogeneity is consistent with previous studies showing that facultative symbionts can differ between females and males in both occurrence and abundance, but that the direction and magnitude of these differences vary among host-symbiont systems [71–73]. Sex-associated differences in *Wolbachia* density have also been reported in Auchenorrhyncha: in the planthopper *Sogatella furcifera*, *Wolbachia* density was substantially lower in males than in females [71]. Consistent with this general direction, *Wolbachia* was also more abundant in female *Z. pullula* among individuals in which it was detected. In this case, however, the association requires particular caution, because feminizing *Wolbachia* has been described in *Z. pullula*, where infected genetic males develop as females [62]. Thus, the observed relationship between phenotypic sex and *Wolbachia* abundance may partly reflect the reproductive phenotype induced by the symbiont rather than an effect of host sex on bacterial abundance itself.

The remaining bacteria, many likely plant-associated or transient, were rarely associated with sex (10 of 61 occurrence and 9 of 42 abundance responses; Table S10), and their occurrence was more often male-biased (8 of 10), most consistently for *Erwinia*, a plant-associated genus that includes plant pathogens, in *N. lineatus*, *P. spumarius*, and *S. bisonia*.

### Geography, host genetic structure and parasitoids contribute additional, taxon-specific variation

Among the modelled factors, which bacteria an individual of a given species carried was most strongly linked to where it was collected, whereas how much it carried was most strongly linked to its sex and individual differences. The importance of population structure differs among hosts, being strong for facultative symbionts in *Philaenus* spittlebugs [11] but weak in *Macrosteles* leafhoppers [13]. Host genetic divergence also need not alter the ancestral symbionts – in *V. abdominalis*, the *Karelsulcia*-*Nasuia* symbiosis remained stable across cryptic host lineages [21]. Population identity can capture host plants, local conditions, and host genetic structure, which our sampling does not separate.

Most variation in bacterial occurrence nonetheless remained unexplained, as in other HMSC analyses of wild insect microbiota [15]. Because bacteria present in all individuals of a host were not modelled, the occurrence models were dominated by facultative and low-prevalence bacteria, many likely transient or plant-derived [74]. Such bacteria are expected to vary mainly among individuals and environments rather than with host traits [64], and Tjur’s R² is typically low for rare responses [75]. Individual traits that we did not measure, such as adult age, reproductive state, or undetected early parasitoid stages, may contribute further. In contrast, the abundance models, which included the consistently present nutritional symbionts, explained most of the variation, suggesting that the host biology structures symbiont loads more than their occurrence. Cross-validated predictive performance was low, however (Table S9), so these associations describe the sampled populations rather than predicting the symbionts of new individuals.

Sex associations with occurrence and abundance sometimes ran in opposite directions. In *N. lineatus*, *Wolbachia* was detected more often in males but was more abundant in females among individuals with detections. Parasitoid presence explained most of the variation in one of these *Wolbachia* OTUs, although parasitoids were found at similar frequencies in both sexes. Similar separation occurs in other hosts – *Asaia* infected all laboratory-reared adults of *Sogatella furcifera* but reached higher loads in females [76]. Thus, prevalence-based comparisons would have captured only the male bias in detection, so occurrence and abundance need to be analysed separately when assessing sex-associated variation.

### Limitations and conclusions

Quantifying bacterial abundance per insect showed that females carry more symbionts than males: total bacterial load was higher in females in 14 of 16 species (female:male ratios 1.3-5.6), and *Karelsulcia* was more abundant in females in all 14 species that host it. Because ancestral symbionts occur in nearly all individuals of both sexes, prevalence comparison alone would have missed this difference. The bias was not evident in the two Typhlocybinae species, which lack these symbionts, linking it to the biology of vertically transmitted partners. Measuring symbiont loads separately in bacteriomes and ovaries across adult maturation, together with individual body mass, would help separate the contributions of body size, bacteriome development, and accumulation in developing eggs. More broadly, however, occurrence and abundance comparisons captured different, sometimes opposite, sex associations, so quantitative surveys of insect symbionts should record host sex and report both measures.

## Acknowledgements

This project was supported by the Polish National Science Centre grants 2021/41/B/NZ8/04526 (AM) and 2018/31/B/NZ8/01158 (PŁ). Amplicon libraries were sequenced in the Genomics Core Facility in Malopolska Center of Biotechnology Jagiellonian University, whose operation is supported by a grant from the Priority Research Area BioS under the Strategic Programme Excellence Initiative at Jagiellonian University.

During the preparation of this work, the authors used ChatGPT (OpenAI) and Claude (Anthropic) for language editing and coding assistance. All generated content was critically reviewed, verified, and edited by the authors, who take full responsibility for the content of the published article.

## Author contributions

Conceptualization: VA, AM. Data curation: VA, YCGS, AM. Formal analysis: VA, DRG. Funding acquisition: AM, PŁ. Investigation: VA, YCGS, AM, KT, AS, PŁ, MS. Supervision: AM. Visualization: VA. Writing – original draft: VA, AM, PŁ. Writing – review and editing: all authors.

## Conflicts of interest

The authors declare no competing interests.

## Funding

This project was supported by the Polish National Science Centre grants 2021/41/B/NZ8/04526 (AM) and 2018/31/B/NZ8/01158 (PŁ).

## Data availability

Raw amplicon sequencing reads analysed in this study are available in the NCBI Sequence Read Archive (SRA). The study-specific deposit is available under BioProject PRJNA1547332. Additional reads for *Aphrophora* specimens are available under BioProjects PRJNA1404420, PRJNA1404330, PRJNA1404139, and PRJNA1404137. Additional reads for *Verdanus abdominalis* specimens are available under BioProject PRJNA1403467.

Supplementary Methods, tables, data files and figures are available in the Figshare repository (https://doi.org/10.6084/m9.figshare.c.8904538).

HMSC scripts, input data and results, and host phylogeny files are available at GitHub (https://github.com/v-andriienko/Auchenorrhyncha-host-sex-symbionts).

## Notes

https://github.com/v-andriienko/Auchenorrhyncha-host-sex-symbionts

https://doi.org/10.6084/m9.figshare.c.8904538

### Competing Interest Statement

The authors have declared no competing interest.

