## Supplementary Methods for "Host sex shapes true hoppers’ symbiont abundance but rarely occurrence"


### DNA extraction and amplicon library preparation

DNA extraction and amplicon library preparation followed the protocol described in detail in [1]. Individual insects were placed into 2 ml tubes containing 195 µl of lysis buffer (0.4 M NaCl, 10 mM Tris-HCl, 2 mM EDTA, 2% SDS) [2, 3], 5 µl of proteinase K, and ceramic beads of varying sizes. Samples were homogenized in an Omni Bead Raptor Elite homogenizer (30 s at 5 m/s, repeated twice) and incubated at 56°C for 2 h. For DNA extraction, 40 µl of homogenate was transferred to a deep-well plate, and 20,000 copies of the quantification spike-in plasmid Ec5502 [4] were added to each sample. DNA was purified using SPRI beads at a bead-to-sample volume ratio of 2:1 and suspended in 20 µl of TE buffer.

Libraries were prepared using a two-step PCR workflow targeting six marker regions: bacterial 16S rRNA V4 and V1-V2, mitochondrial COI, fungal ITS1 and ITS2, and 18S rRNA V7-V8. The first PCR used target-specific primers carrying variable-length inserts (16S rRNA and COI primers only) and adapter tails. Purified products were used as templates for a second PCR that added sample-specific index combinations. Primer sequences, reaction mix compositions and cycling conditions are provided in Table S2. Libraries were checked by agarose gel electrophoresis, pooled approximately equimolarly, and sequenced on an Illumina NextSeq 2000 using 600-cycle P2 flow cells at the Małopolska Center of Biotechnology, Jagiellonian University. Negative controls were included at the DNA extraction, first PCR, and indexing PCR stages, and positive controls at the DNA extraction and first PCR stages. Samples for which no COI barcode was recovered in the multi-target PCR were re-amplified separately using only the COI primer pair.

### Sequence processing

Amplicon sequencing data were processed using the workflow described in [1] (https://github.com/KarolHub/Phorid-Microbiota). Demultiplexed reads were split into separate batches by target (16S rRNA V4, 16S rRNA V1-V2, COI, ITS1, ITS2, and 18S rRNA V7-V8), and primer sequences were trimmed. Reads were then processed with a custom workflow combining PEAR [5], VSEARCH [6], UNOISE3 [7], and USEARCH [8]. Reads were quality-filtered and merged, and the resulting contigs were dereplicated, denoised, and screened for chimeras. Amplicon sequence variants (ASVs) were inferred from the filtered sequences and clustered into operational taxonomic units (OTUs) at 97% sequence similarity. Taxonomy was assigned using the SINTAX algorithm, with MIDORI v239 [9] as the reference database for host COI barcodes and SILVA v138 [10] for 16S rRNA sequences.

### Decontamination and filtering of the 16S rRNA dataset

The 16S rRNA ASV table was decontaminated using negative controls included at different stages of sample preparation (Fig. S1; File S1). Each ASV was classified as a putative symbiont only if its maximum relative abundance in biological samples was more than ten times its maximum relative abundance across negative controls. ASVs flagged as contaminants but occurring at high relative abundance in multiple biological samples were reviewed manually to avoid removing genuine symbionts detected at low read counts in a blank. Reads classified as spike-ins were separated and used to estimate absolute bacterial abundances (File S2).

Following control-based decontamination, the 16S rRNA dataset was further curated manually. Non-target sequences, unassigned or poorly resolved taxa, and OTUs represented by ≤10 reads across metadata-linked samples were removed. Potential contaminants were also removed based on their representation in controls, their distribution among samples, or previous reports of reagent and laboratory contamination [11].

Two host-specific filters were applied to the ancestral nutritional symbionts *Karelsulcia*, *Nasuia*, *Zinderia*, and *Vidania* to reduce potential cross-sample contamination. First, for each genus within each host species, the 97%-similarity OTU with the highest read count was retained along with its constituent ASVs. Second, a genus was considered present in an individual if at least one of its retained ASVs had a nonzero read count. If the genus was detected in fewer than 50% of individuals of a given host species, all read counts for that genus were set to zero within that host species.

### Statistical analysis and modelling details

For alpha diversity, spike-in-normalized ASV abundances were rounded to integers before observed richness and the Shannon and Simpson indices were calculated. PERMANOVA (adonis2) and tests of multivariate dispersion (betadisper) were run with 9,999 permutations. For host species sampled in more than one region, region was tested in a separate model, and the sex test was repeated with permutations restricted within regions. In the linear mixed model of total bacterial abundance, residual variance was allowed to differ among host species. SIMPER (9,999 permutations) was run with ASV abundances summed per OTU.

In the HMSC models, random levels were modelled with latent factors. Each model was run with four MCMC chains, and the thinning interval was increased stepwise (1, 10, 100, 1,000 and 10,000), retaining 250 posterior samples per chain, until convergence was achieved. Convergence diagnostics and model fit for each host species are given in Table S9.
