## Supplementary Figures S1-S5 for "Host sex shapes true hoppers’ symbiont abundance but rarely occurrence"

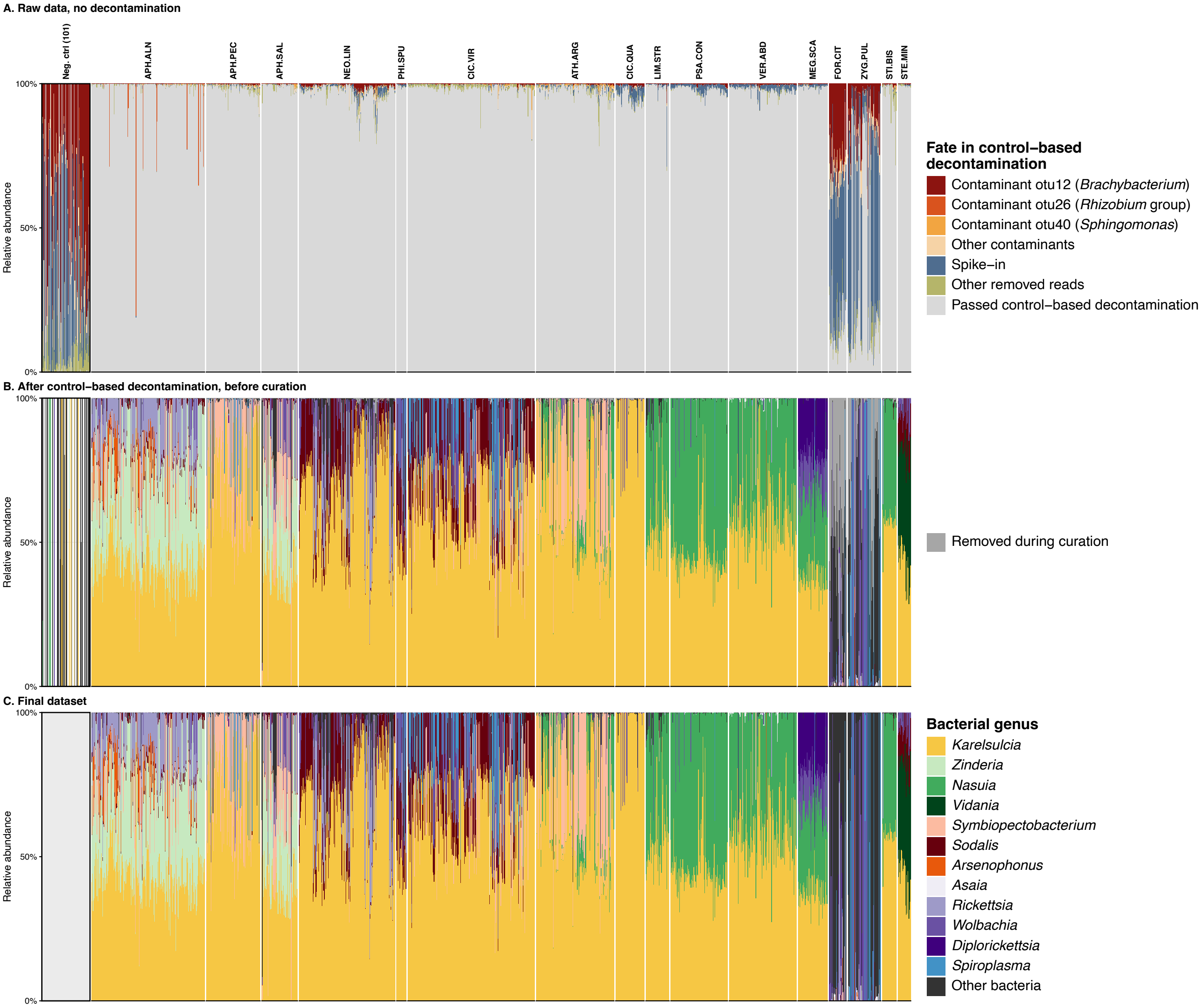



**Figure S1.** 16S rRNA V4 decontamination summary.

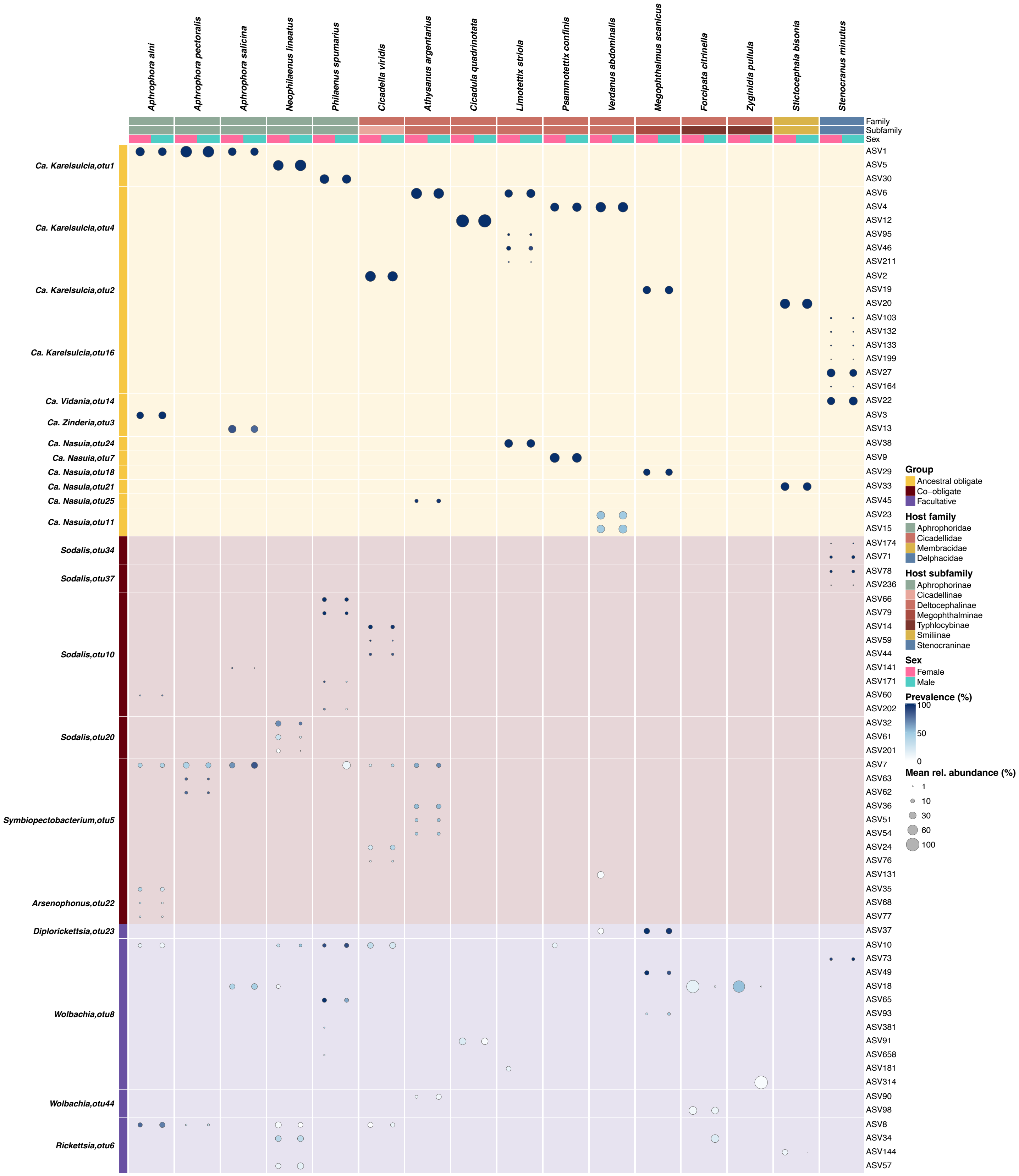


**Figure S2.** Prevalence and mean relative abundance of individual bacterial ASVs by host sex across 16 Auchenorrhyncha species, grouped into three symbiont categories and nested by parent OTU. Only ASVs reaching ≥0.5% of total reads within at least one host species are shown. Dot colour indicates prevalence (% of individuals in which the ASV was detected); dot size indicates mean relative abundance among samples in which the ASV was detected.

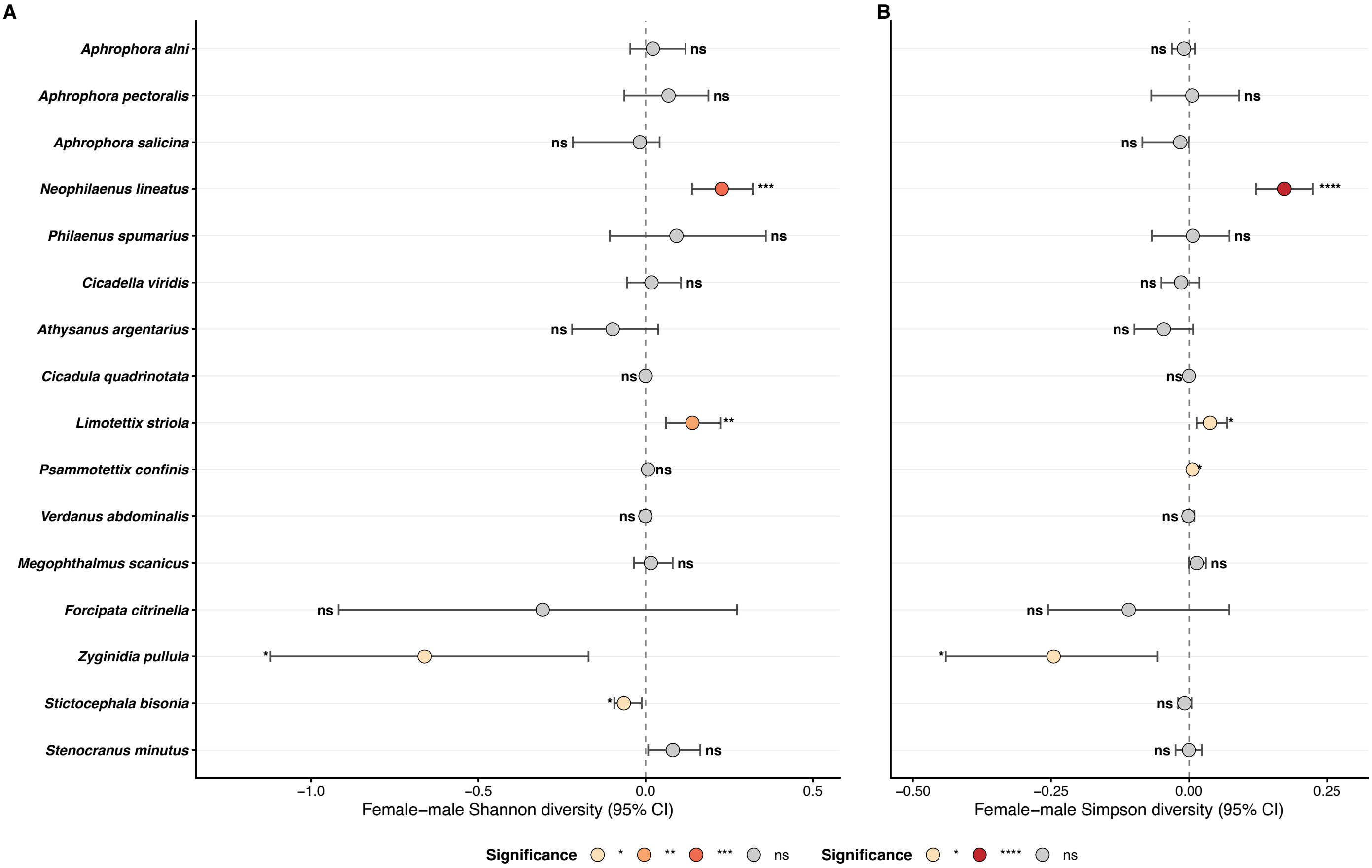


**Figure S3.** Female-male effect sizes for community diversity across 16 Auchenorrhyncha species, shown for (A) Shannon diversity and (B) Simpson diversity. Points show the Hodges-Lehmann estimate of the location shift (female-male) from the Wilcoxon rank-sum test, with horizontal bars indicating 95% confidence intervals; species are ordered taxonomically in both panels. The dashed vertical line marks no difference. Point fill indicates FDR-adjusted significance. Significance levels: **** $q < 0.0001$, *** $q < 0.001$, ** $q < 0.01$, * $q < 0.05$, ns – not significant.

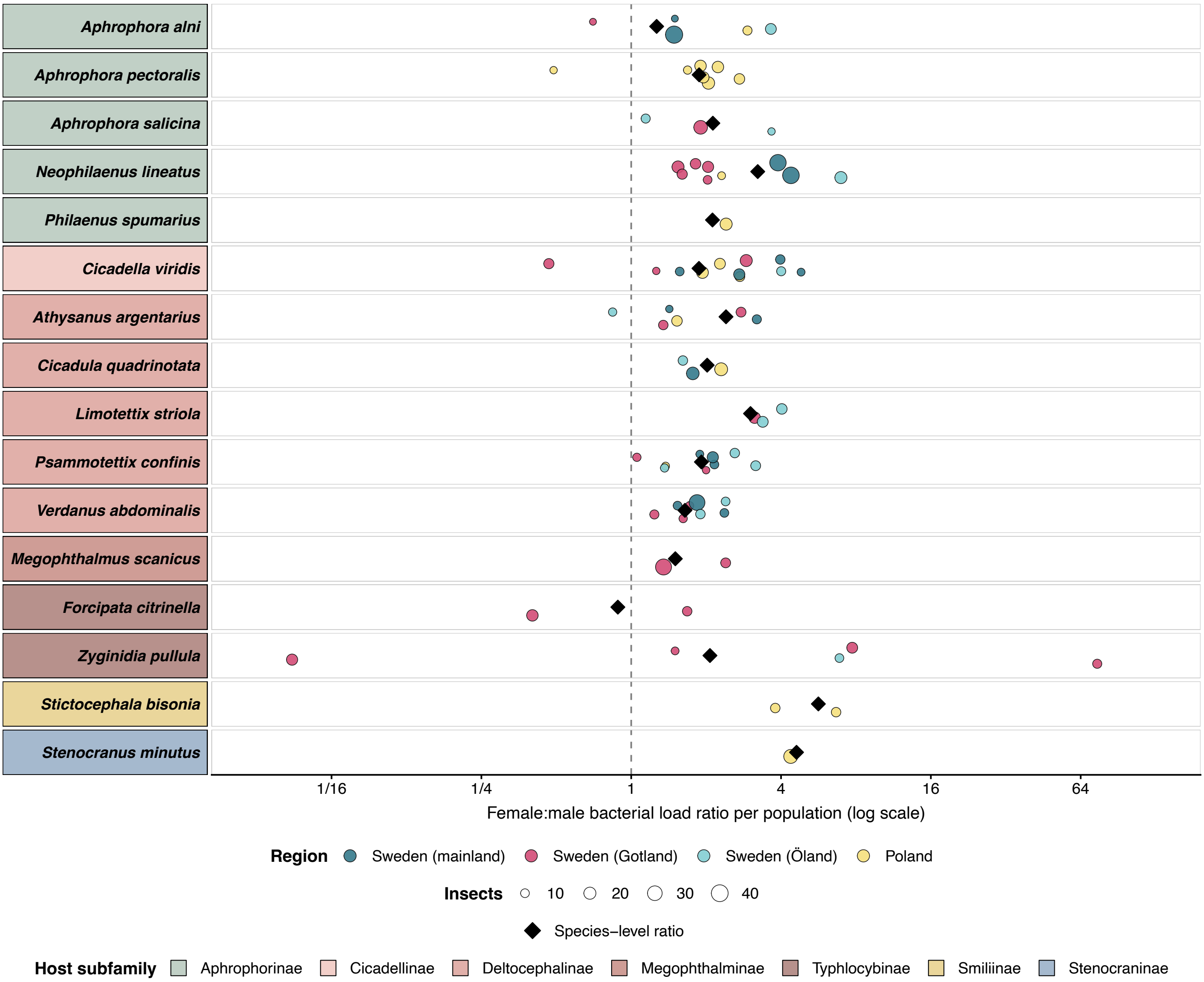


**Figure S4.** Female:male ratios of total absolute bacterial abundance per population across 16 Auchenorrhyncha species. Points show population-level ratios of geometric mean abundance (populations with ≥3 individuals per sex), coloured by region and sized by sample size. Black diamonds show species-level ratios (Hodges-Lehmann estimate). The dashed line marks equal abundance in both sexes.

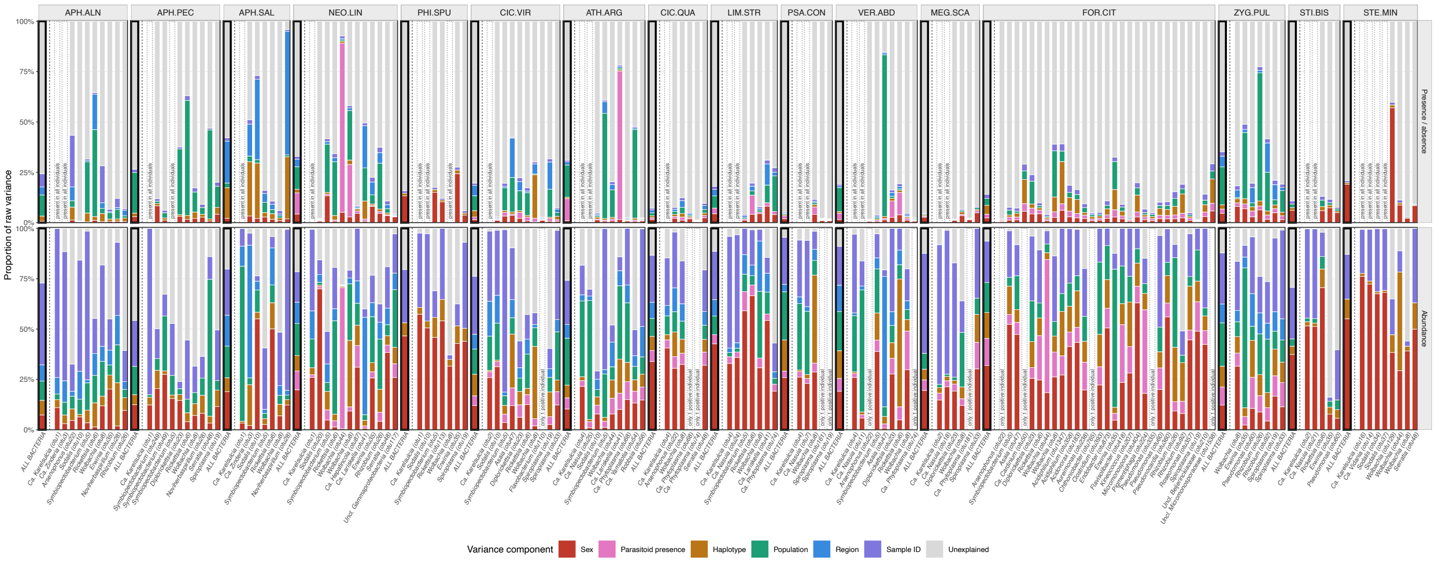


**Figure S5.** Variance partitioning of symbiont occurrence and abundance across 16 Auchenorrhyncha host species. Bars show proportions of total raw variance for all bacterial OTUs included in the host-specific HMSC models (OTUs contributing ≥0.05% of a species' total absolute abundance; 5-29 per species; Table S9), with occurrence above and abundance below. Black-outlined bars show the mean across bacterial responses within each host species. Empty slots mark responses that could not be modelled: occurrence of OTUs present in all individuals, and abundance of OTUs detected in only one individual.
